# Accurate detection of 8-oxoguanosine from nanopore direct RNA sequencing using an attention-based neural network

**DOI:** 10.64898/2026.12.24.772771

**Authors:** Zhuo-Xing Shi, Shu Wu, Hao-Xian Zhou, Qi-Kun Ou, Xue-Tong Zhou, Ying-Feng Zheng, Feng Zhang, Zhen-Yu Ju

## Abstract

Nanopore direct RNA sequencing offers a promising approach for detecting oxidative RNA damage, yet dedicated models for identifying 8-oxo-7,8-dihydroguanosine (8-oxo-rG/O8rG) from nanopore RNA signals remain underdeveloped. Here, we present PoreFormer-RNA, a dual-branch attention-based neural network that integrates current waveforms with basecaller-derived sequence, quality and event features for read-level classification. To generate labelled training data, we engineered RNA adapters containing guanosine (rG) or O8rG at a defined position flanked by randomized nucleotides, with labels assigned according to adapter source. Trained on the first sequencing batch, PoreFormer-RNA achieved 98.64% balanced accuracy on held-out reads from that batch and 97.93% on 2.44 million eligible reads from a second batch, compared with 96.62% for a current-only model. Per-window current normalization improved cross-batch transfer across all six evaluated basecalling settings. On a fixed holdout set from the second batch, incorporating target-batch reads into training increased balanced accuracy from 97.94% to 98.19%. These findings demonstrate that integrating complementary waveform and event representations supports accurate read-level discrimination of rG- and O8rG-containing RNA adapters across two sequencing batches with distinct current distributions.

## Introduction

Oxidation of guanosine to 8-oxo-7,8-dihydroguanosine (8-oxo-rG/O8rG) can alter RNA function through effects on translation and molecular recognition. Oxidized guanosine in a coding sequence can impede ribosomal elongation, whereas site-specific oxidation of miR-1 can redirect target recognition [1,2]. Nanopore direct RNA sequencing measures ionic current during RNA translocation and provides a basis for detecting modification-associated signal changes at the level of individual molecules [3]. Analyses of oxidatively damaged RNA have used alterations in ribosomal RNA basecalls to identify candidate damage sites and chromatographic measurements to characterize oxidation products [4]. However, attributing a signal difference to a specific oxidative lesion remains challenging because sequence context, signal acquisition and the basecalling model can produce overlapping effects on current and basecalling features.

Studies of N□-methyladenosine detection have addressed training-label uncertainty through complementary approaches, including multiple-instance learning from site-level modification labels [5] and synthetic RNA controls with defined modification patterns [6]. These approaches highlight the importance of label provenance and sequence context when developing direct RNA classifiers. For O8rG, an experimental reference system must also permit assessment of whether discrimination is retained across sequencing runs with different signal distributions. We therefore constructed paired reverse transcription adapter (RTA) pools containing rG or O8rG at the same intended position, flanked by randomized RNA nucleotides. This design retains a shared nominal adapter architecture while varying the local sequence context around the target residue. Read-level labels assigned by adapter source provide a basis for model development and for evaluating classification across sequencing batches.

We developed PoreFormer-RNA to integrate current waveforms and basecaller-defined events from the same adapter window. The waveform encoder extends the attention-based modelling strategy of PoreFormer, which classified DNA methylation using current signals aggregated across reads at genomic positions [7]. PoreFormer-RNA instead operates on individual reads and incorporates a second encoder for called bases, quality scores, event timing and local current statistics. Using two sequencing batches, we assessed transfer across runs and basecalling configurations, quantified the contributions of current normalization and event features, and examined the effect of incorporating training reads from the second batch.

## Results

### Engineered RNA adapters provide labelled signal windows across sequencing batches

We designed two reverse transcription adapter (RTA) pools with a guanosine (rG) or O8rG residue at the centre of a seven-nucleotide RNA segment. Three randomized nucleotides on each side of the target residue provided 4,096 possible flanking sequence contexts. A common DNA oligonucleotide paired with the adapter strand and contained a terminal T□ □ tract for hybridization to the RNA poly(A) tail (Fig. 1a). Applying the same four initial extraction filters to both batches yielded 3.04 million current windows in Batch 1 and 2.47 million in Batch 2 (Fig. 1b). The extracted intervals were located near the end of the basecalled sequence and the beginning of the acquired signal: median relative midpoint positions were 94-95% and 5-7%, respectively (Fig. 1c,d). These positions were consistent with the expected location of the adapter. The number of exported current samples matched the corresponding raw-signal interval lengths.

**Fig. 1.**
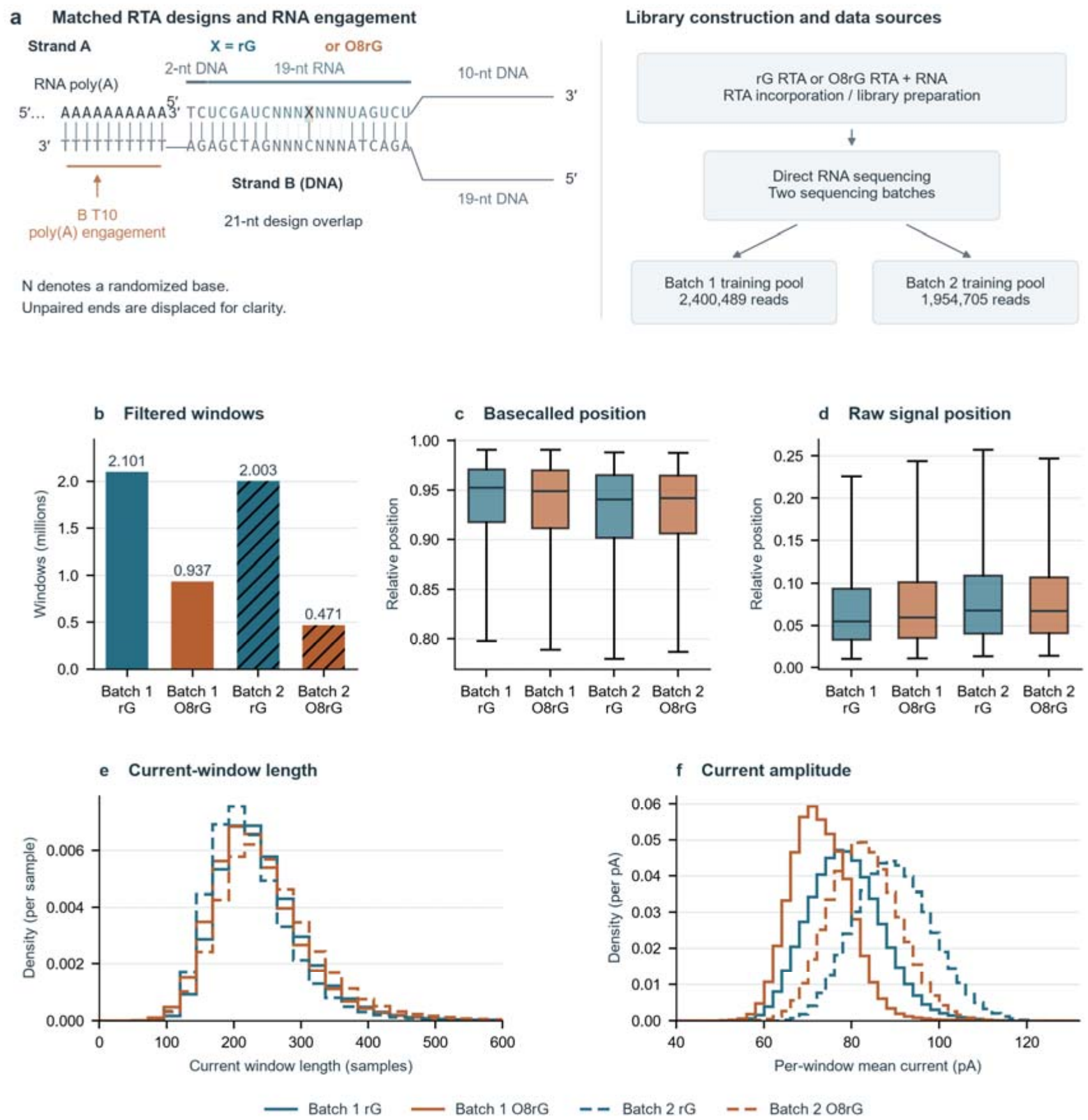
Adapter design and signal distributions across two sequencing batches. **(a)**, Adapter architecture and library preparation. The randomized RNA segment of oligoA contains rG or O8rG at position X, and the terminal T□ □tract of oligoB hybridizes to the RNA poly(A) tail. Training-pool counts correspond to v6 SUP data. **(b)**, Numbers of current windows retained after the four initial extraction filters described in Methods. **(c,d)**, Relative midpoint positions of the target interval in the basecalled read (c) and acquired current signal (d). Boxes indicate the interquartile range, centre lines indicate medians and whiskers indicate the 1st and 99th percentiles. **(e,f)**, Probability densities of current-window length, using 24-sample bins (e), and mean current per window, using 2-pA bins (f). Densities are normalized by all windows passing the initial filters. Displayed ranges of 0–600 samples and 40-132 pA include at least 99.49% and 99.99% of observations in each group, respectively; complete ranges are provided in Supplementary Table 12. Colour denotes adapter class, and line style denotes sequencing batch.

Current-window length and amplitude differed between the two batches. Median window length decreased from 228 to 204 samples for rG and increased from 216 to 240 samples for O8rG (Fig. 1e). Both adapter classes showed higher current amplitudes in Batch 2. The median of the per-window means currents increased from 78.31 to 89.38 pA for rG and from 72.53 to 82.68 pA for O8rG (Fig. 1f). For each class, the between-batch shift exceeded the difference between classes within either batch. These distributions indicate that classification based on absolute current amplitude may be sensitive to batch-associated variation.

### Integrating waveform and event features improves cross-batch classification

PoreFormer-RNA integrates the current waveform with basecaller-derived sequence, quality and event features from the same adapter window. We assessed the contribution of the event representation by comparing the complete model with a current-only classifier that used the same waveform encoder (Fig. 2).

**Fig. 2.**
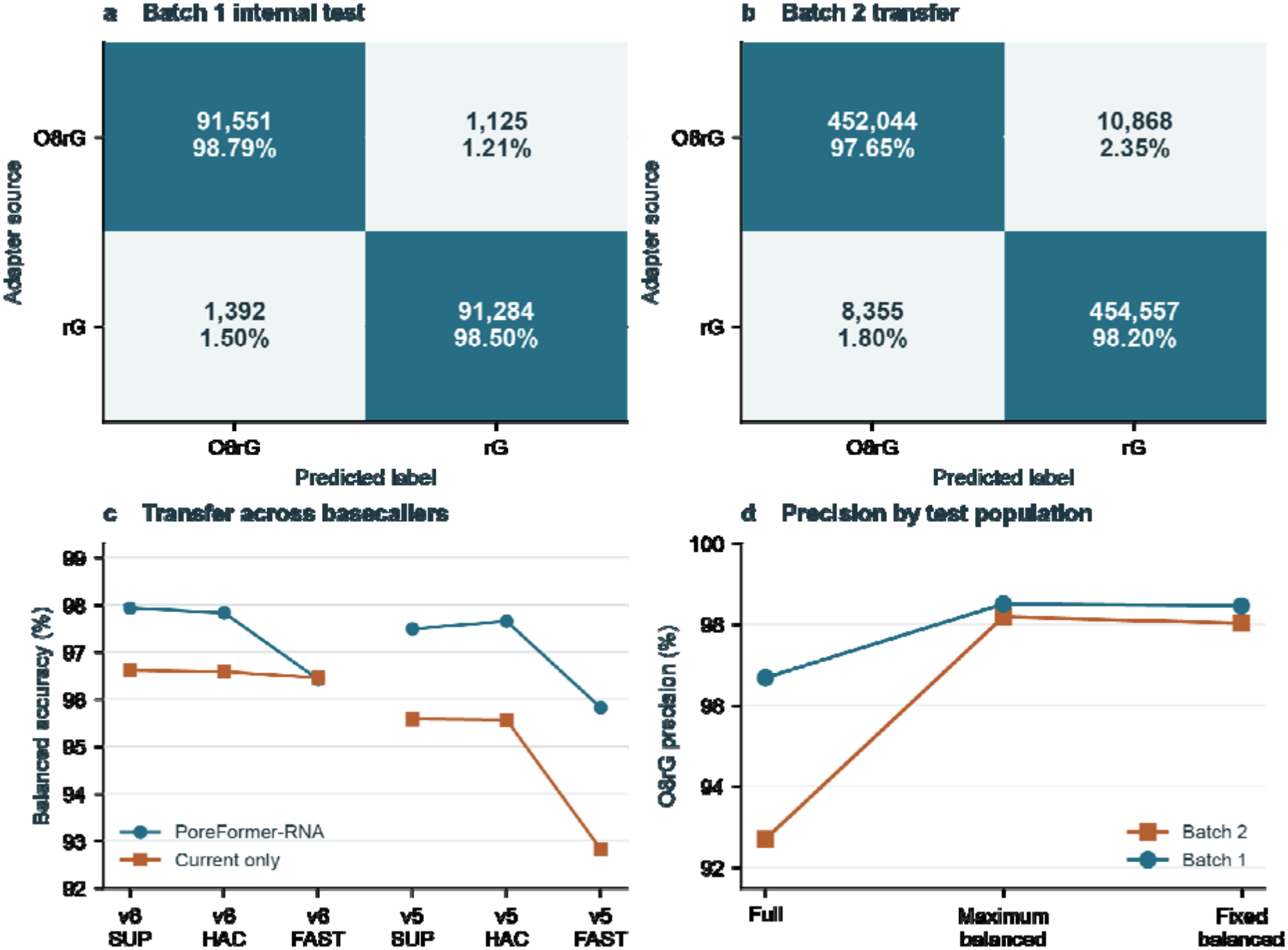
Classification performance within and across sequencing batches. (a,b), PoreFormer-RNA confusion matrices for the largest class-balanced subsets of the v6 SUP Batch 1 test population (a; 92,676 reads per class) and Batch 2 test population (b; 462,912 reads per class). Each cell reports the read count and percentage within the true adapter-source class. **(c)**, Balanced accuracy of PoreFormer-RNA and the current-only comparator on all eligible Batch 2 reads for each basecalling setting. Both classifiers were trained on v6 SUP Batch 1 data. **(d)**, O8rG precision in the v6 SUP Batch 1 and Batch 2 test populations, evaluated using all eligible reads, the largest balanced subsets and fixed-size subsets of 17,462 reads per class. All predictions used the same probability threshold of 0.5.

Both models were trained on Batch 1 reads processed with the RNA004 v6 super-accuracy (SUP) basecaller and evaluated on Batch 2 using the checkpoints selected on Batch 1 validation data. PoreFormer-RNA achieved a balanced accuracy of 98.64% on 299,829 held-out Batch 1 reads and 97.93% on all 2,443,227 eligible Batch 2 reads processed with the same basecaller. On the latter population, the current-only comparator achieved 96.62%, corresponding to a paired improvement of 1.31 percentage points (read-level 95% confidence interval, 1.28-1.34). The area under the receiver operating characteristic curve increased from 0.99083 to 0.99401. Recall increased from 95.53% to 97.65% for the O8rG class and from 97.70% to 98.20% for the rG class.

Confusion matrices were visualized using the largest class-balanced subset of each batch to facilitate comparison at equal class prevalence (Fig. 2a,b). O8rG precision differed between the full and balanced test populations. The full Batch 2 population contained 18.95% O8rG-labelled reads and yielded an O8rG precision of 92.70%, whereas the balanced subset yielded 98.19% at the same decision threshold (Fig. 2d). This difference reflects the dependence of precision on class prevalence.

The event branch improved balanced accuracy in five of the six Batch 2 basecalling settings when all eligible reads were evaluated (Fig. 2c). In the v6 fast setting, an increase in O8rG recall was offset by a decrease in rG recall, resulting in a balanced accuracy 0.04 percentage points below that of the current-only comparator. When evaluation was restricted to reads recovered under all six settings, PoreFormer-RNA instead showed a 0.26-point advantage in this setting. Thus, small performance differences were sensitive to the composition of the population retained after extraction and filtering.

### Per-window normalization improves transfer, with basecaller-dependent contributions from event features

The two branches encode complementary representations of the same current window (Fig. 3a). The waveform branch uses a convolutional Transformer to capture signal patterns at multiple scales. The event branch uses the basecaller move table to segment the waveform and combines event-level current statistics with called bases, quality scores and timing features in a recurrent encoder. A learned gate weights the event representation before fusion with the waveform representation.

**Fig. 3.**
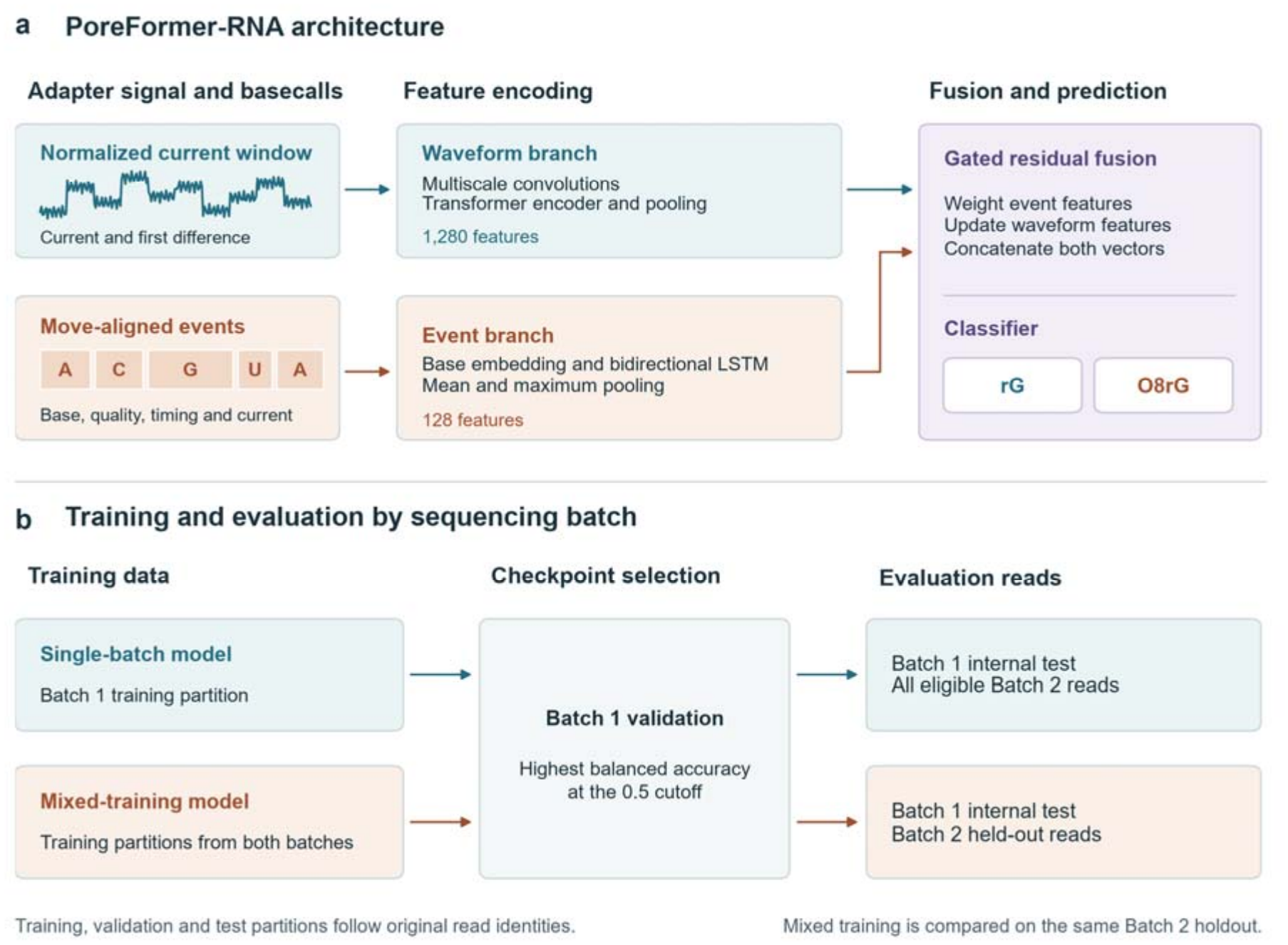
PoreFormer-RNA architecture and training schemes. **(a)**, The waveform branch encodes current and its first difference, while the event branch encodes called bases, quality scores, timing features and current summaries from the same window. Gated residual fusion incorporates event features into the waveform representation before classification. The waveform and event sequence are schematic. LSTM, long short-term memory. **(b)**, Single-batch training uses the Batch 1 training partition, whereas mixed training uses the training partitions of both batches. Checkpoints are selected using Batch 1 validation data. Direct comparisons between the two schemes use the same held-out Batch 2 reads.

Raw calibrated current was informative within Batch 1. For models trained with v6 SUP data, current in picoamperes yielded an internal balanced accuracy of 98.77%, compared with 98.64% for normalized digitized current. The relative performance reversed in Batch 2, where normalized current yielded 97.93% compared with 97.38% for raw picoampere current (Fig. 4a). Per-window percentile-based normalization improved transfer in all six settings for both digitized and picoampere representations. The two normalized representations yielded similar mean balanced accuracies across settings (97.19% and 97.20%, respectively), consistent with cancellation of the calibration offset and scale under this normalization.

**Fig. 4.**
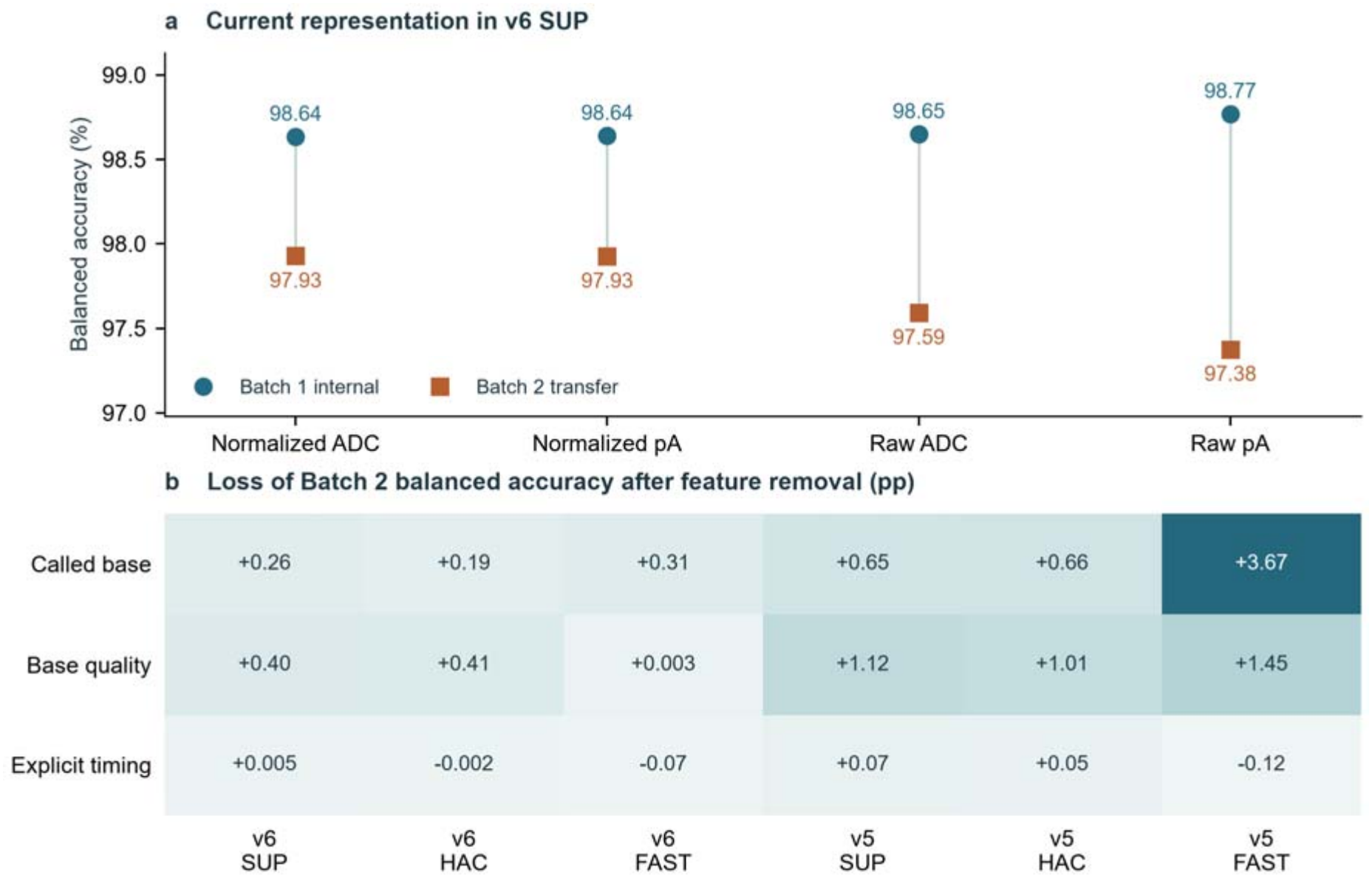
Effects of current normalization and event-feature ablation. **(a)**, Balanced accuracy of models trained on v6 SUP Batch 1 data using the indicated current representations. Lines connect the internal and cross-batch evaluations of each model. ADC denotes digitized current; pA denotes calibrated current in picoamperes. Normalized representations use the per-window percentile-based scaling defined in Methods. **(b)**, Decrease in Batch 2 balanced accuracy after removal of each event-feature group and model retraining, expressed in percentage points. Positive values favour the complete model. Comparisons within each basecalling setting use the same eligible reads. The timing ablation retains move-based segmentation and event-current summaries.

To assess the contribution of individual event-feature groups, we retrained the model after removing each group separately. Across the four high-accuracy (HAC) and SUP settings, removing base-quality features reduced Batch 2 balanced accuracy by an average of 0.73 percentage points, compared with 0.44 points after removing called-base identity. In the v5 fast setting, called-base identity contributed most strongly, with a 3.67-point decrease upon removal (Fig. 4b). Removing the explicit timing features changed mean balanced accuracy across all six settings by only 0.01 points. This ablation retained move-based segmentation and the resulting event-current summaries and therefore did not remove all information associated with event timing.

### Cross-basecaller evaluation supports transfer across model configurations

We evaluated the effect of the training basecaller by fitting PoreFormer-RNA separately to Batch 1 reads processed with the v5 and v6 HAC and SUP models. Two recurrent comparators, adapted from the DeepMod2 and DeepSignal2 architectures, were trained on the same four datasets [8,9]. PoreFormer-RNA achieved higher balanced accuracy in all 48 paired comparisons defined by four training settings, six test settings and two comparator architectures (Fig. 5), with improvements of 0.28-5.34 percentage points. Each comparison used the same training setting and test reads. The results reflect differences in input representation, network capacity and training schedule among the task-specific implementations.

**Fig. 5.**
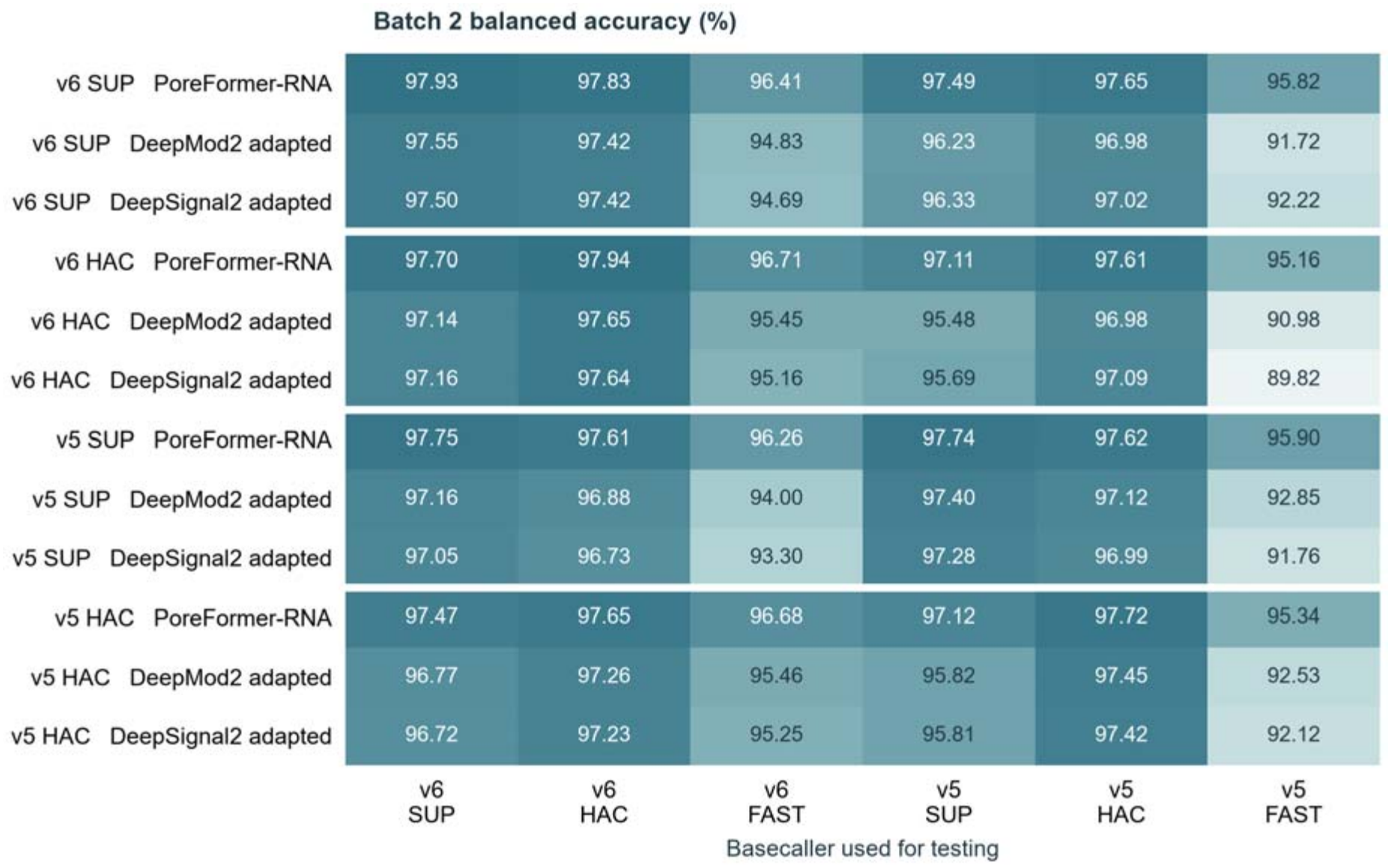
Cross-basecaller performance of PoreFormer-RNA and adapted recurrent comparators. Each cell reports balanced accuracy (%) on the complete eligible Batch 2 population for the indicated test basecaller. Rows are grouped by the basecaller used to prepare the training data. The DeepMod2 and DeepSignal2 comparators are adapted architectures trained on the same Batch 1 adapter reads as PoreFormer-RNA within each training setting. Eligible read populations may differ between columns because each basecaller determines its own extracted windows.

The highest-performing training configuration depended on the test basecaller. For example, the v6 HAC-trained PoreFormer-RNA achieved 96.71% balanced accuracy on Batch 2 v6 fast reads, compared with 96.41% for the v6 SUP-trained model. Rankings also depended on read eligibility. Across the full eligible populations for all six test settings, the v6 and v5 SUP-trained models achieved mean balanced accuracies of 97.19% and 97.15%, respectively. On the intersection of eligible reads across all six settings, the corresponding means were 94.88% and 94.95%. This intersection retained only 2.20% of O8rG reads and 23.99% of rG reads eligible under v6 SUP, indicating substantial class-dependent selection of the shared-read population.

### Including target-batch training data improves performance on a shared holdout set

We assessed whether incorporating labelled reads from Batch 2 improved classification of its held-out reads. For each SUP basecaller, an additional PoreFormer-RNA model was trained on the combined training partitions of both batches, with the number of sampled reads per epoch held constant. Batch 1 validation reads were used for checkpoint selection in both training schemes. The single-batch and mixed-training models were then compared on the same Batch 2 test partition, which was excluded from parameter fitting in both schemes (Fig. 3b).

For v6 SUP, mixed training increased balanced accuracy from 97.94% to 98.19% on 244,001 held-out Batch 2 reads, an improvement of 0.25 percentage points (read-level 95% confidence interval, 0.20-0.30). For v5 SUP, balanced accuracy increased from 97.80% to 98.06% on 181,083 reads, an improvement of 0.26 points (0.19-0.33). Both mixed-training models achieved higher balanced accuracy across all six basecalling settings on the Batch 2 holdout (Fig. 6). On the original Batch 1 v6 SUP test population, balanced accuracy was 98.69% after mixed training and 98.64% after single-batch training.

**Fig. 6.**
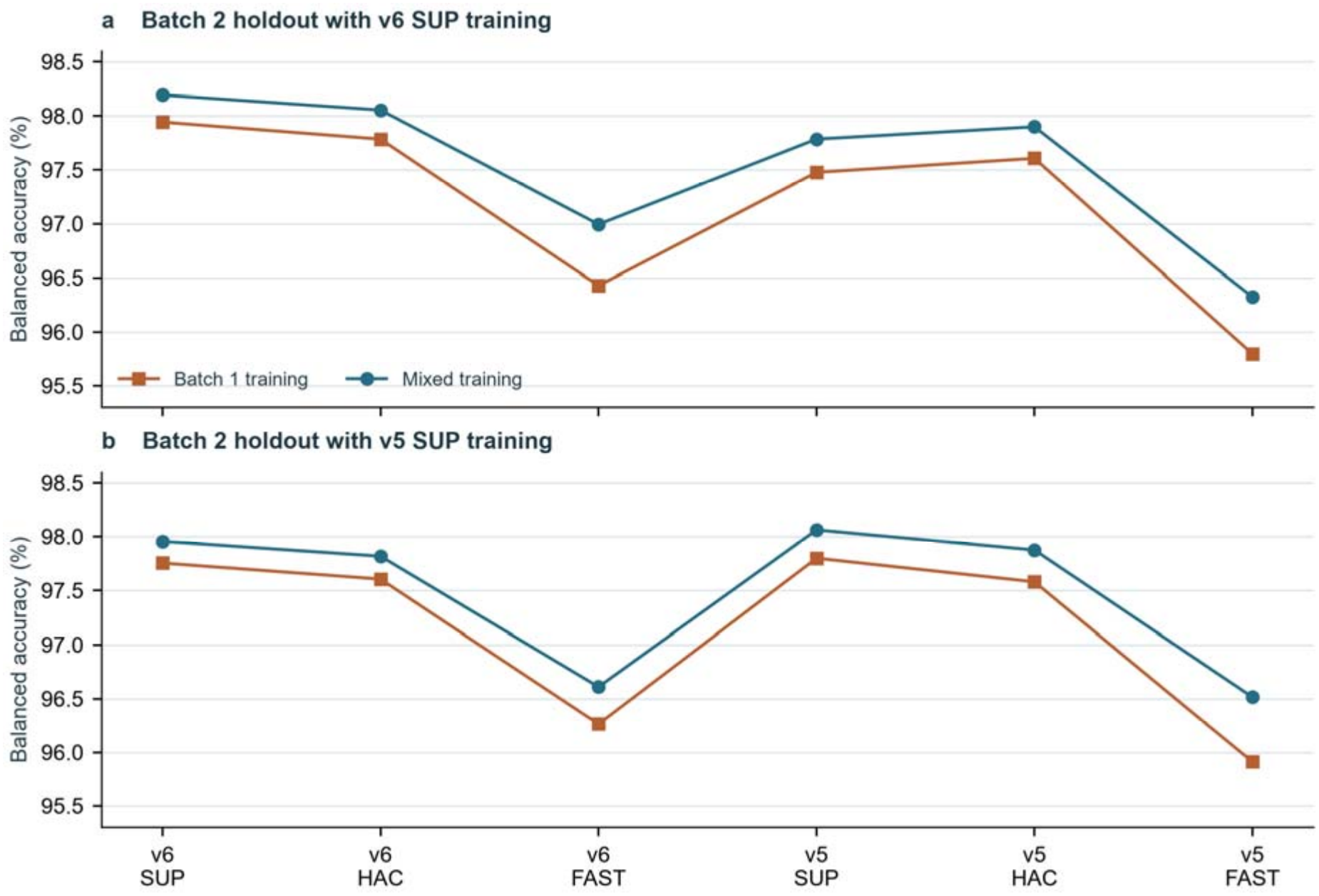
Effect of mixed training on a shared Batch 2 holdout. Balanced accuracy of single-batch and mixed-training PoreFormer-RNA models trained with v6 SUP **(a)** or v5 SUP **(b)** data. Within each test basecalling setting, both models are evaluated on the same held-out Batch 2 reads. Holdout populations range from 120,076 reads for v5 fast to 244,001 reads for v6 SUP, with read identities potentially shared across settings.

## Discussion

PoreFormer-RNA combines a randomized RNA adapter system with complementary representations of nanopore signals for read-level classification of signals from rG and O8rG adapter libraries. In the two batches examined, high classification performance was retained despite a substantial shift in absolute current amplitude. Per-window normalization reduced dependence on the current scale, while the event branch incorporated sequence, quality and temporal features derived from the same waveform. Their integration improved balanced accuracy by 1.31 percentage points over current-only classification in the full Batch 2 v6 SUP evaluation, with increased recall for both classes. These results support the use of joint waveform and event modelling in the development of O8rG-associated signal classifiers.

The contribution of basecalling involved both feature informativeness and read selection. Base-identity and quality ablations had configuration-dependent effects, and requiring successful extraction under all six basecalling settings disproportionately excluded O8rG reads. Moreover, shared read identity did not ensure identical signal-window coordinates across basecallers. Performance differences therefore reflect both the information represented by the model and the composition of the eligible read population. Class-specific recovery rates and classification metrics should be reported together when assessing a basecalling configuration. The difference in O8rG precision between the full and balanced test populations further illustrates the need to interpret predictive performance at the relevant class prevalence.

Including labelled reads from the target batch produced modest improvements on its held-out population. Mixed training increased both the pool of distinct reads and the diversity of acquisition conditions, so their individual contributions cannot be resolved by this comparison. Evaluation was also limited to two batches and one training seed, with prior inspection of Batch 2 during development. Accordingly, the reported confidence intervals quantify read-level uncertainty conditional on the fitted models and observed runs; they do not measure variability across independent syntheses, sequencing batches or training repetitions. These distinctions are particularly relevant to the small gains observed after mixed training.

The present evidence concerns engineered adapter-source classification. Both batches used the same synthesis material, leaving adapter class associated with sequencing order. Randomized flanks broaden the possible sequence contexts, but read-level partitioning permits the same context to occur in training and test sets. Independent syntheses, counterbalanced sequencing order, repeated training and prospective evaluation on an additional batch would strengthen the assessment of reproducibility. Chemical characterization of the intended lesion is also necessary, particularly because O8rG can undergo further reactions under oxidative conditions [10]. The adapter system provides a basis for such method development; extension to native RNA will require validation of lesion identity, position and abundance within transcript bodies, including evaluation in previously unseen sequence contexts.

## Methods

### Adapter design and direct RNA sequencing

Two 31-nucleotide oligoA pools were designed, each comprising two DNA residues, a 19-residue RNA segment and a 10-residue DNA tail. The target rG or O8rG residue occupied position 12; randomized RNA residues occupied positions 9-11 and 13-15. Positions 1-21 of oligoA were designed to pair antiparallel with positions 40-20 of a common 50-nucleotide DNA oligonucleotide, oligoB. The terminal T□ □ tract of oligoB hybridizes to the poly(A) end of the input RNA. Sequences are shown in the 5′-to-3′ direction using synthesis notation: the prefix r denotes a ribonucleotide, and N denotes a randomized base. The duplex schematic represents the intended complementarity of the randomized pools.

**oligoA containing rG:** TCrUrCrGrArUrCrNrNrNrGrNrNrNrUrArGrUrCrUTAGTAGGTTC

**oligoA containing O8rG:** TCrUrCrGrArUrCrNrNrN8-oxo-rGrNrNrNrUrArGrUrCrUTAGTAGGTTC

**Common oligoB:** GAGGCGAGCGGTCAATTTTAGACTANNNCNNNGATCGAGATTTTTTTTTT

Direct RNA libraries were prepared using the rG- or O8rG-containing adapters at the poly(A)-associated junction. Both sequencing batches used the same synthesized oligonucleotide material.

Within each batch, we simultaneously constructed libraries for rG and O8rG and then sequenced them separately. Labels were assigned according to the adapter library of origin.

### Basecalling and signal-window extraction

Reads were processed with Dorado RNA004 v5 and v6 model families using FAST, HAC and SUP configurations. For SUP basecalling, the recorded configurations were Dorado 0.7.2 with rna004_130bps_sup@v5.0.0 and Dorado 2.0.1 with rna004_sup@v6.0.0. Both commands included “--emit-moves” and “--no-trim”.

The adapter was identified in each basecalled sequence using a 31-nucleotide alignment template, and template positions 9-15 were projected onto the read. In this template, the randomized region was represented by the fixed sequence TACGTAC; mismatches in this interval could therefore reflect the adapter design. The corresponding POD5 current window was extracted using the RNA orientation, Dorado move table, model stride and trimmed-sample offset [11]. Ungapped basecalls, Phred quality scores and sample-boundary coordinates were exported in the same order as the waveform. Consecutive identical boundaries indicated a called position with no assigned current samples.

### Window filtering, current distributions and dataset partitioning

For the window-distribution analyses in Fig. 1b-f and Supplementary Fig. 2, four initial filters were applied to every data row in the v6 SUP extraction tables. The adapter alignment had to end at or beyond 80% of the basecalled read length; the whole-read quality score had to be at least 10; and the upstream poly(A) region had to contain at least four adenines and an adenine fraction of at least 70%. The corresponding command is retained in Supplementary Methods.

Relative interval positions were calculated by dividing the midpoint of each extracted interval by the full basecalled-read length or acquisition length, using zero-based, half-open endpoints. Basecalled and raw-signal intervals were expressed in the orientations of their respective representations. Current samples were converted to picoamperes as (ADC + offset) × scale using the per-read POD5 calibration parameters, and current amplitude was summarized as the mean within each window. Binned probability densities were calculated as the number of windows in each bin divided by the bin width and the total number of qualifying windows for the corresponding batch and adapter class. The denominator included repeated read identifiers and observations outside the displayed range.

Model development required an additional window-length filter of 100-500 current samples and exactly one passing window per read, adapter source and basecalling setting. Original read identifiers determined nominal 80:10:10 training, validation and test partitions, with assignments shared across basecalling settings. Checkpoints for both training schemes were selected using Batch 1 validation data. Transfer from the Batch 1-trained model was evaluated on all eligible Batch 2 reads. Direct comparisons between single-batch and mixed-training models used the same Batch 2 test partition; Batch 2 reads used for mixed training were drawn exclusively from its training partition. The main v6 SUP training and evaluation populations are listed in Table 1. Batch 2 had been inspected during method development and was therefore not a prospectively untouched validation dataset.

**Table 1.** Principal read populations used for v6 SUP training and evaluation.

| Population | O8rG | rG | Total | Use |
|---|---|---|---|---|
| Batch 1 training | 738,597 | 1,661,892 | 2,400,489 | Single and mixed training |
| Batch 1 validation | 92,658 | 208,003 | 300,661 | Checkpoint selection |
| Batch 1 internal test | 92,676 | 207,153 | 299,829 | Test after either scheme |
| Full eligible Batch 2 | 462,912 | 1,980,315 | 2,443,227 | Single-batch transfer |
| Batch 2 holdout | 46,468 | 197,533 | 244,001 | Single versus mixed |

Counts refer to unique model-eligible reads after window-length and single-window filtering. The Batch 2 holdout is a subset of the full eligible Batch 2 population.

### Waveform and event representations

Each digitized current sample x was transformed by per-window percentile-based normalization: z = 4(x − Q□ □)/(Q□ □ - Q□ □) - 2, where Q□ □ and Q□ □ denote the first and 99th percentiles of the window. Degenerate ranges were mapped to zero, and values outside [-2, 2] were retained without clipping. Waveforms were stored as float16 and converted to float32 during loading. Each waveform was right-padded to 500 samples, with padded positions masked. Normalization experiments used the same architecture with raw digitized current, raw current in picoamperes or percentile-normalized picoampere current.

The waveform branch received two channels: normalized current and one-half of its first difference. Four parallel convolutional branches with kernel sizes of 3, 9, 21 and 31, together with a max-pooling branch, generated a representation with a stride of two. A projection to 256 channels was followed by five encoder blocks incorporating eight-head attention, local convolution and feedforward layers. The classification token, attention-weighted pooling, masked mean, standard deviation and maximum were combined into a 1,280-dimensional waveform vector. The current-only comparator classified this vector directly.

The event branch combined a 16-dimensional called-base embedding with nine numerical features. Five described timing: log-scaled duration, duration fraction, relative start, relative end and a nonzero-duration indicator. Two summarized event current, using its mean and standard deviation, and two described Phred quality, using the quality score divided by 40 and a known-quality indicator. A projection to 64 channels and a bidirectional long short-term memory (LSTM) layer with 32 hidden units per direction encoded up to 64 called positions. Masked mean and maximum pooling generated a 128-dimensional event vector. For gated fusion, the concatenated waveform and event vectors underwent layer normalization and linear projection. Gating weights were calculated as twice the sigmoid of the projected values and applied to the event features. A linear projection of the gated event vector was added to the waveform vector. The updated waveform vector and gated event vector were passed to a classifier with hidden widths of 256 and 128. The rG component of the softmax output was used as the predicted probability of the rG class.

### Model training, feature ablation and comparator architectures

Models were trained from random initialization with seed 42 using AdamW and a OneCycle learning-rate schedule. The primary model used a global batch size of 2,048 across eight workers, a peak learning rate of 0.0004 and weight decay of 0.015. Each epoch sampled two million reads with replacement. Single-batch training assigned equal expected sampling weight to the two classes; mixed training assigned equal expected weight to each of the four batch-by-class groups.

The loss combined cross-entropy with label smoothing of 0.02 and a pairwise ranking term weighted by 0.03. Signal augmentation comprised noise, amplitude scaling and contiguous time masks, with event boundaries preserved. For raw-current models, perturbations were calculated in normalized coordinates and mapped back to the original scale. Latent MixUp used an initial parameter of 0.1. Validation used an exponential moving average of the model weights, with decay capped at 0.9995. Checkpoints were selected by the highest Batch 1 validation balanced accuracy within a 35-epoch budget, with early stopping after ten epochs without improvement. The primary model checkpoint was selected at epoch 15 (Supplementary Fig. 1).

Event-feature ablations were evaluated by independently retraining models with the called-base embedding, both quality fields or all five timing fields set to zero. Each ablated model retained the waveform and both event-current features. The recurrent comparators used the same eligible training reads and normalized digitized current. The DeepMod2 adaptation used a two-layer bidirectional LSTM with basecalls and event statistics, including dwell time, current mean and standard deviation, quarter-event means, median, median absolute deviation and quality [8]. The DeepSignal2 adaptation used parallel sequence and current encoders, 16 interpolated samples per event and a three-layer bidirectional fusion LSTM [9]. Both comparator architectures were trained from random initialization for the RNA adapter task. Each had a 100-epoch budget and used the same validation selection criterion and early-stopping patience as PoreFormer-RNA.

### Performance evaluation and statistical analysis

Reads were assigned to the rG class when the predicted rG probability exceeded 0.5 and to the O8rG class otherwise. This threshold was fixed for validation and testing. Inference used the selected model weights with training augmentation, MixUp and dropout disabled. Balanced accuracy was defined as the mean of the two class-specific recalls. Additional metrics included the area under the receiver operating characteristic curve and O8rG precision. Averages across basecalling settings assigned equal weight to each setting.

Performance was evaluated on complete eligible test populations at their observed class ratios and on balanced subsets containing equal numbers of reads from each source. The largest balanced subset retained all reads from the smaller class and selected an equal number from the larger class by deterministic ranking of read identifiers. Fixed-size balanced subsets contained 17,462 reads per class, selected using the same ranking. Shared-read comparisons across basecallers used the intersection of eligible read identifiers under all six settings. Because extraction was performed separately for each setting, shared identity did not require identical waveform boundaries. Agreement between windows recovered under the two SUP settings is described in Supplementary Table 9.

Paired changes in balanced accuracy were estimated from read-level differences in prediction correctness. Each read received a score of +1 when only the candidate model was correct, −1 when only the comparator was correct and zero when both predictions had the same correctness. The paired estimate was the mean of the two class-specific mean scores. Its standard error was one-half of the square root of the sum of the two class-specific sampling variances of the mean. Normal-approximation 95% confidence intervals were calculated conditional on the fitted models and observed runs, assuming independence of reads within each class. These intervals describe read-level uncertainty in the evaluated populations.

## Data and code availability

The data supporting this study, together with the PoreFormer-RNA source code and trained model weights, will be made publicly available prior to publication in a peer-reviewed journal.

Researchers interested in accessing these resources before their public release may contact the corresponding author.

## Author contributions

Z.Y.J., F.Z., and Z.X.S. conceived and designed the study. S.W., H.X.Z., and X.T.Z. performed the sequencing experiments. Q.K.O. and Z.X.S. trained the model and performed the bioinformatics analyses. Q.K.O., Y.F.Z., and Z.X.S. coordinated data and computational resources. S.W., H.X.Z., Q.K.O., and Z.X.S. wrote the manuscript and prepared the figures. Z.Y.J., F.Z., and Y.F.Z. provided scientific guidance and revised the manuscript. All authors read and approved the final version of the manuscript.

## Competing Interests Statement

The authors declare no competing interests.

## Notes

### Competing Interest Statement

The authors have declared no competing interest.

