## Supplementary Methods, Supplementary Fig. 1 and Supplementary Fig. 2 for "Accurate detection of 8-oxoguanosine from nanopore direct RNA sequencing using an attention-based neural network"

### Supplementary information

#### Supplementary Methods

Initial extraction-table filtering was performed using the command below. The four criteria correspond to adapter-alignment end position, whole-read quality, upstream adenine count and upstream adenine percentage, respectively, as defined in Methods.

awk 'NR>1 && $5>=0.8 && $16>=10 && $19>=4 && $20>=70'

#### Supplementary Figures

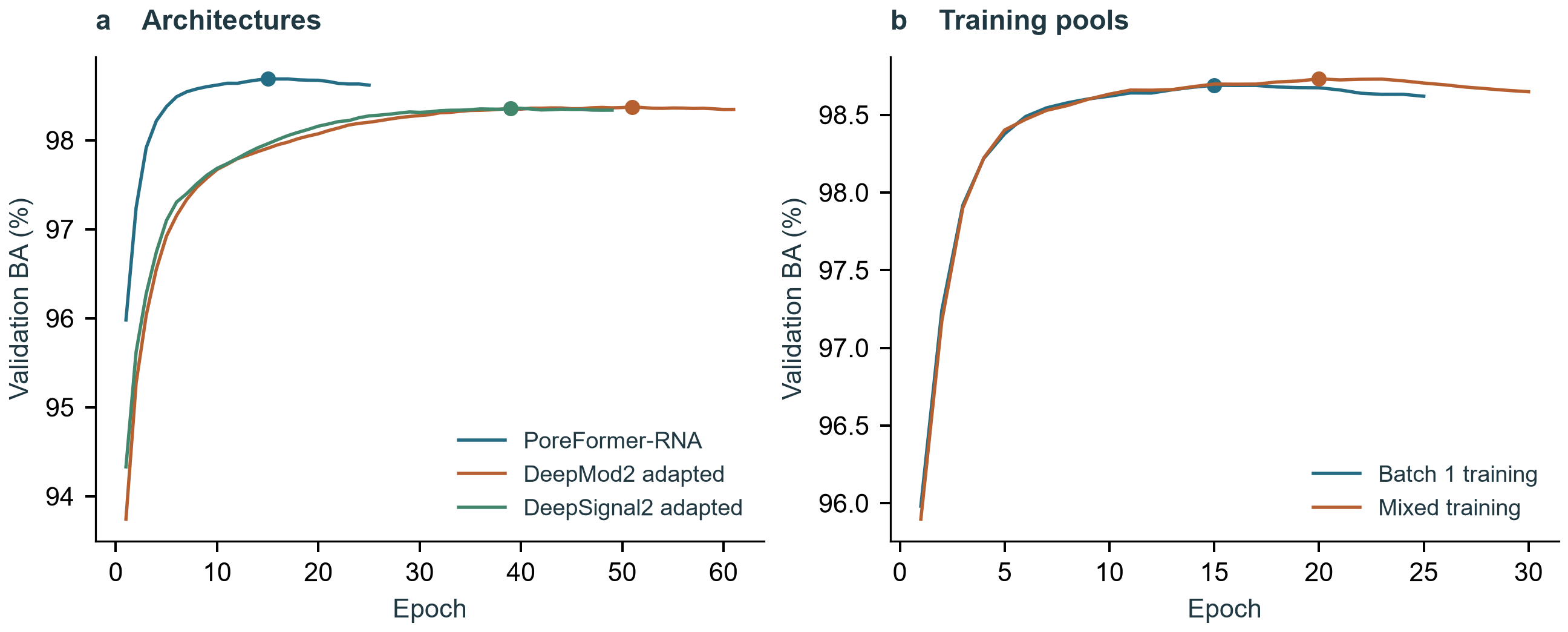

**Supplementary Fig. 1 | Validation trajectories for models trained with v6 SUP data.** **(a)**, PoreFormer-RNA and the two adapted recurrent comparator architectures. **(b)**, PoreFormer-RNA trained using Batch 1 alone or the combined training partitions of both batches. All trajectories are evaluated on the same 300,661 Batch 1 validation reads. Circles mark the checkpoints selected for testing.

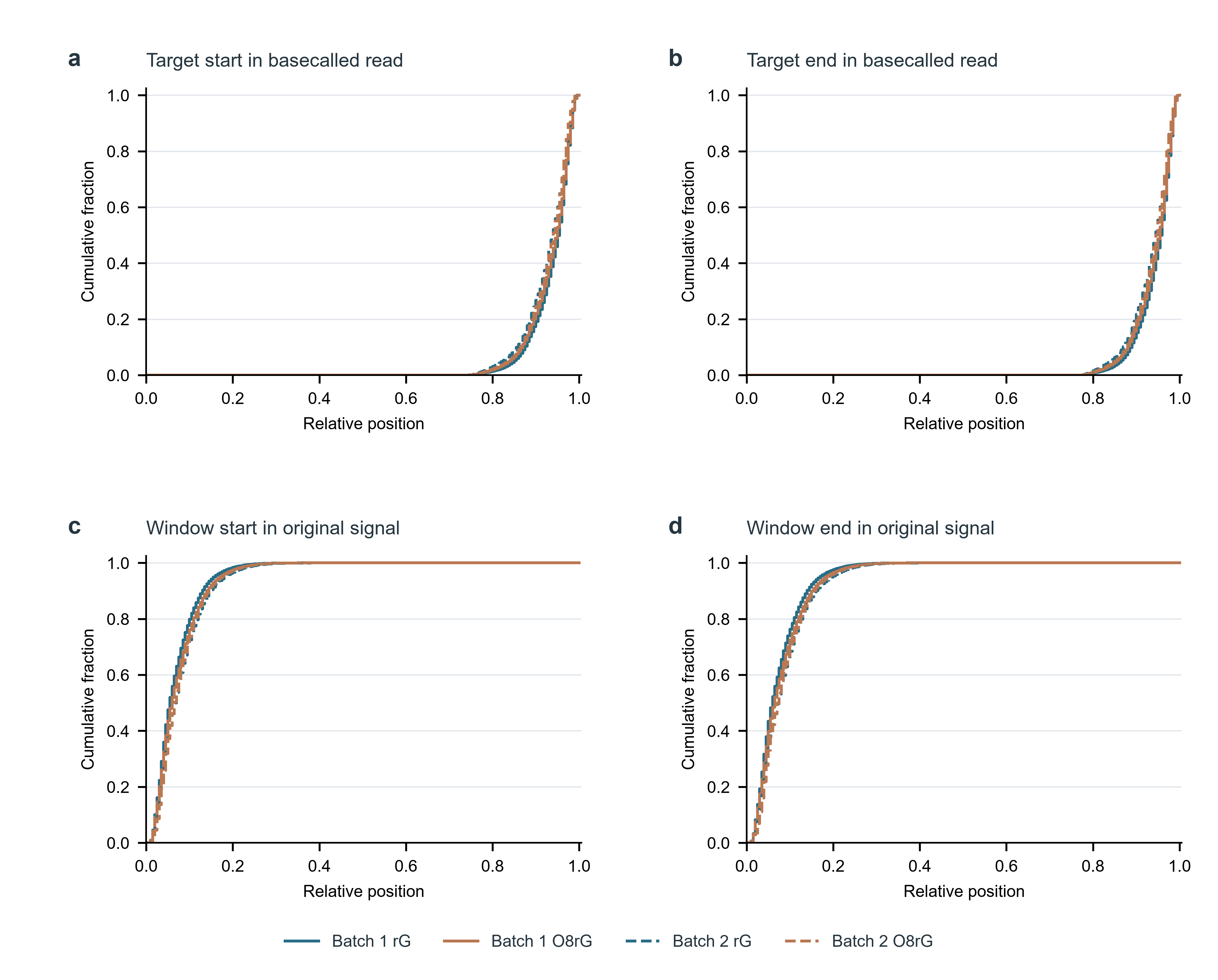

**Supplementary Fig. 2 | Complete relative-position distributions of extracted adapter windows.** Cumulative distributions of interval starts and ends in basecalled reads **(a,b)** and original current arrays **(c,d)**. Each curve includes all windows from the corresponding batch and adapter class that pass the four initial extraction filters described in Methods. The distributions use bins of width 0.005 on each relative-coordinate axis.
